# Retrograde emergence of respiratory bronchioles during proximodistal lung alveologenesis

**DOI:** 10.64898/2026.12.07.772029

**Authors:** Yuko Shimamura, Suhur Abdi, Kai Tada, Dai Shimizu, Akihiro Miura, Hemanta Sarmah, Junichi Tanaka, Anri Sawada, Youngmin Hwang, Shreya Kumar, Rachel Warren, Toan Nguyen, Kazuhiro Furuhashi, Shouichi Maruyama, Kazuhiko Yamada, Stijn De Langhe, Munemasa Mori

**Affiliations:** Division of Pulmonary and Critical Care Medicine, Department of Medicine, Mayo Clinic, Rochester, MN, USA; Columbia Center for Human Development, Department of Medicine, Columbia University Medical Center, New York, NY 10032, USA; Department of Nephrology, Nagoya University Graduate School of Medicine, Nagoya, Aichi, Japan; Department of Surgery, Johns Hopkins University, Baltimore, MD, USA

**Keywords:** Lung development, Respiratory bronchiole, Alveologenesis, Swine, SOX2, AQP5

## Abstract

How developmental timing and positional information are integrated to place specialized structures within growing organs remains poorly understood. Respiratory bronchioles are a pathologically vulnerable hybrid niche between airway and alveolus, but they lack a clear counterpart in conventional mouse models, which has limited analysis of their ontogeny. Here, we mapped respiratory bronchiole emergence in proximal, intermediate and distal regions of fetal swine lungs at embryonic day (E) 80, E90 and E104. Coimmunostaining for AQP5 and SOX9 showed that alveologenesis began proximally and advanced distally. Distal regions retained more SOX9-positive buds at E80, whereas AQP5 intensity was higher proximally at E90. Respiratory bronchiole formation followed the opposite spatial pattern. At E104, SOX2-positive columnar epithelial structures flanked by AQP5-positive alveolar type 1 (AT1) cells were more abundant distally than proximally, whereas the fractions of P63- and SCGB3A2-positive cells showed no statistically significant regional differences. A subset of SOX2-positive respiratory bronchiole cells displayed apical AQP5 staining, preferentially in the respiratory bronchiole niche of distal regions, identifying a candidate transitional population whose lineage remains unknown. These findings reveal opposing regional patterns of alveolar epithelial maturation and respiratory bronchiole abundance in the growing lung.

**Summary statement:** In fetal swine lungs, respiratory bronchioles form preferentially in distal regions, opposing the proximal-to-distal progression of alveolar epithelial maturation.

## Introduction

During organogenesis, specialized structures essential for organ function emerge at characteristic developmental stages, as illustrated by the sensory epithelium of the cochlea, the glomerular filtration barrier of the kidney and the developing lung (Cardoso and Lü, 2006; Chen and Segil, 1999; Eremina et al., 2003; Mori and Cardoso, 2025; Morrisey and Hogan, 2010). In vertebrate somitogenesis, the segmentation clock coordinates the timing of somite formation with boundary placement and anteroposterior identity (Aulehla et al., 2008; Dubrulle et al., 2001; Palmeirim et al., 1997). Outside such well-characterized segmentation systems, how positional identity and developmental timing are coordinated remains less clear. This question is particularly relevant to branched organs: repeated branching expands three-dimensional epithelial trees as distinct cell populations emerge in different regions of the lung, kidney, mammary gland and salivary gland (Alanis et al., 2014; Chatzeli et al., 2023; Ewald et al., 2008; Metzger et al., 2008; Shakya et al., 2005).

In the mouse lung, SOX9 marks distal branching-tip progenitors, whereas SOX2 marks the developing conducting-airway epithelium (Alanis et al., 2014; Chang et al., 2013; Mahoney et al., 2014). A wave of branching morphogenesis is followed by a wave of SOX2+ conducting-airway differentiation (Alanis et al., 2014). Glucocorticoid-dependent termination of the latter establishes the bronchoalveolar duct junction (BADJ), the sharp boundary between the conducting and gas-exchange compartments (Alanis et al., 2014). Mesenchymal glucocorticoid receptor signaling also promotes fetal lung maturation (Bird et al., 2014). In the adult mouse lung, the BADJ harbors bronchioalveolar stem cells (BASCs) that coexpress the club cell marker CCSP and the alveolar type 2 cell marker SP-C (Kim et al., 2005). This canonical framework converts the temporal progression and termination of developmental programs into a discrete spatial boundary (Alanis et al., 2014).

The distal lungs of humans and several other mammals, however, contain a structure that departs from this binary organization: the respiratory bronchiole (RB) (ten Have-Opbroek et al., 1991; Umeda et al., 2025). RBs are the first alveolated airways (ten Have-Opbroek et al., 1991; Umeda et al., 2025). They are located immediately distal to the terminal bronchiole and are defined by columnar epithelial cells flanked by alveolar type 1 (AT1) cells (ten Have-Opbroek et al., 1991; Umeda et al., 2025). Rather than resolving into either airway or alveolus at a single boundary, an RB generates mixed interfaces between the two epithelial compartments along one branch (ten Have-Opbroek et al., 1991; Umeda et al., 2025). In adult human RBs, bronchiolar epithelium containing ciliated, secretory and basal cells directly abuts cuboidal and flattened alveolar epithelial cells (ten Have-Opbroek et al., 1991). RBs also harbor SCGB3A2+ respiratory airway secretory (RAS) cells, which act as unidirectional progenitors for alveolar type 2 cells under Notch and Wnt control (Basil et al., 2022). How developmental timing and anatomical position generate and position this hybrid territory remains unresolved (Tyler et al., 1988; Tyler et al., 1989).

Beyond posing a developmental problem, the RB is also a regenerative and disease-susceptible interface (Basil et al., 2022; Pinkerton et al., 1995; Wright and Churg, 1984). In rhesus monkeys, inhaled particles preferentially deposit on alveolated RB walls and are retained longer than in conducting airways (Pinkerton et al., 1995). Asbestos-related small-airway lesions and silicotic nodules are examples of dust-associated lung pathology (Jagirdar et al., 1996; Wright and Churg, 1984). Coal workers’ pneumoconiosis can also be accompanied by focal emphysema (Rom, 1990). RAS cells are transcriptionally altered in chronic obstructive pulmonary disease (COPD), whereas idiopathic pulmonary fibrosis (IPF) features bronchiolization of distal gas-exchanging regions (Adams et al., 2020; Basil et al., 2022; Seibold et al., 2013). In cystic fibrosis (CF), secretory cells dominate CFTR expression and function in human small-airway epithelium, and newborn CF pigs exhibit impaired small-airway mucociliary clearance before infection or inflammation develops (Okuda et al., 2021; Stewart et al., 2024). Thus, diverse lung diseases converge on dysfunction or remodeling of the distal bronchiolar and alveolar interface (Basil et al., 2022; Seibold et al., 2013; Stewart et al., 2024).

Despite this importance, RB ontogeny remains poorly resolved (Tyler et al., 1988; Tyler et al., 1989). Classical studies in fetal rhesus monkeys described RB morphogenesis and epithelial cytodifferentiation, including alveolar outpocketings within distal airways (Tyler et al., 1988; Tyler et al., 1989). However, these studies did not resolve how RB formation relates to regional differences in the timing of alveolar differentiation across the lung (Tyler et al., 1988; Tyler et al., 1989). Progress has been constrained by species-specific anatomy (Basil et al., 2022; Mulka et al., 2026; Umeda et al., 2025). Conventional mice lack a counterpart to the human RB, whereas pigs form distal alveolated bronchioles in which bronchiolar and alveolar epithelia coexist (Basil et al., 2022; Umeda et al., 2025). Mouse models therefore cannot directly reveal how an RB is positioned or assembled (Basil et al., 2022; Umeda et al., 2025), and access to late-stage human fetal lungs is limited (Nikolić et al., 2018).

The fetal pig provides an anatomically relevant and experimentally tractable system to address this gap (Rogers et al., 2008; Shimamura et al., 2022; Umeda et al., 2025). Its size permits proximal, intermediate and distal regions to be analyzed separately within the same lung. Here, we mapped RB emergence in fetal swine lungs at embryonic days 80 (E80), 90 (E90) and 104 (E104) and determined how it relates spatially to alveologenesis. We show that alveologenesis advances along a proximal-to-distal axis, whereas RBs emerge preferentially in distal regions. These findings reveal that the regional distribution of RBs does not simply follow the prevailing gradient of alveolar epithelial maturation.

## Results

### Regional mapping of the developing swine lung from the pseudoglandular to the saccular stage

In the developing lung, the lung buds arise from the foregut and their epithelial tips branch repeatedly toward the periphery (Alanis et al., 2014; Metzger et al., 2008). Like a tree, the lung bud branches repeatedly, from the center outward (Metzger et al., 2008). This branching generates numerous branches and lays the foundation for the alveolar structure (Alanis et al., 2014; Chang et al., 2013). Early branching occurs in proximal regions, whereas peripheral distal branching occurs later in development (Alanis et al., 2014; Metzger et al., 2008). In humans and in large animals, this repetitive branching can place the proximal and distal ends of the same SOX9+ lung bud lineage more than 20 cm apart (Fig. 1A). In large swine organs, which are comparable in size to human organs, such positional differences among progenitor cells may play a decisive role in forming the specialized niches that are essential for organ function. However, how positional information and developmental timing are coordinated during this repetitive niche formation remains poorly understood.

**Fig. 1.**
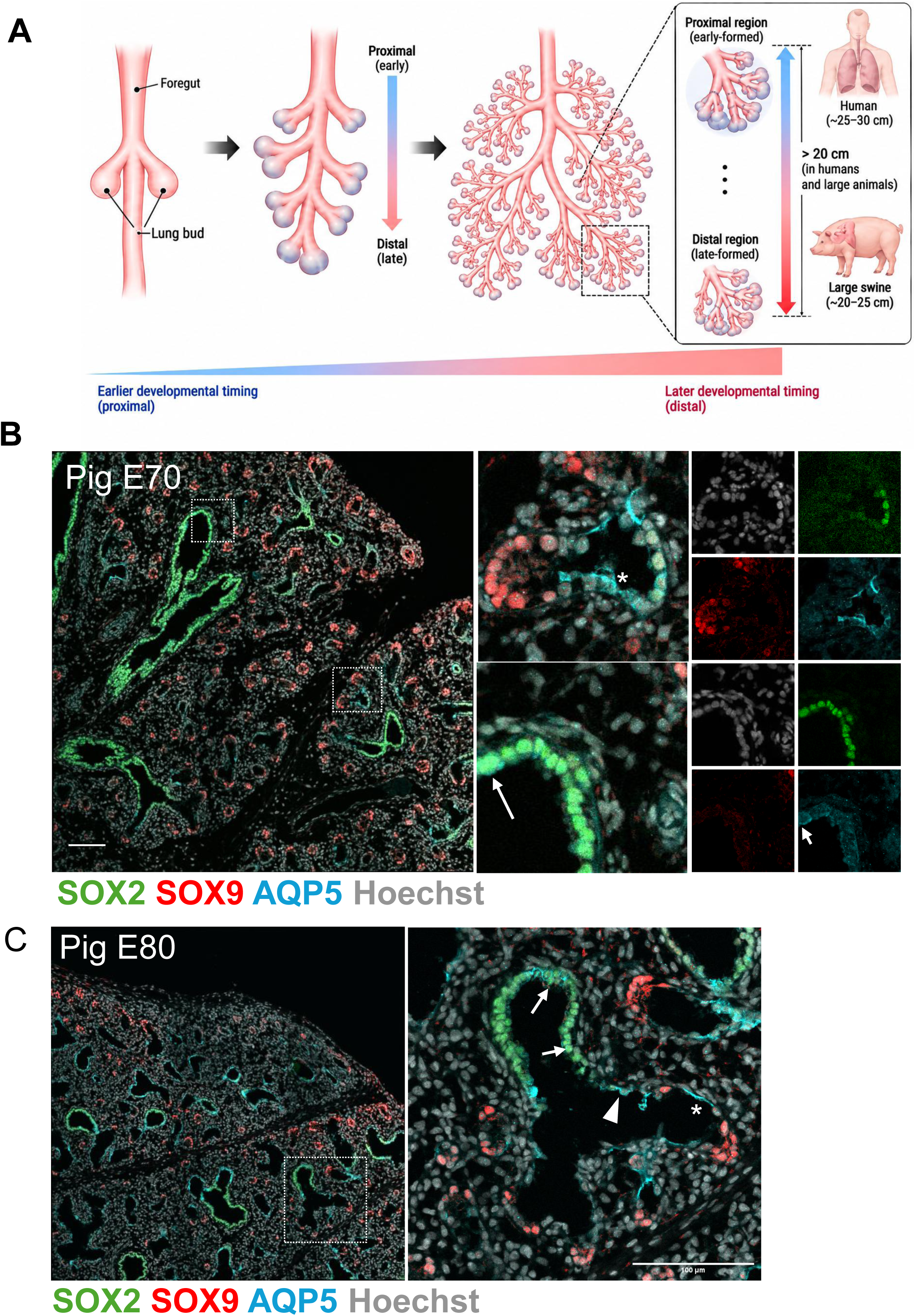
AQP5 expression in the transition zone and airway epithelium during fetal pig lung development. **(A)** Schematic of lung branching morphogenesis. Early branching forms the proximal regions and later branching forms the distal regions, which places the proximal and distal ends of the lung more than 20 cm apart in humans and large swine. **(B)** Coimmunostaining for SOX2 (green), SOX9 (red) and AQP5 (cyan) with Hoechst nuclear staining (gray) in the fetal pig lung at E70 (canalicular stage). Boxed areas are enlarged on the right, with single-channel images. Asterisk, AQP5⁺ flattening cells in the transition zone between SOX9⁺ distal lung tips and SOX2⁺ airway progenitors. Arrows, AQP5⁺SOX2⁺ airway progenitor cells. Scale bar, 100 µm. **(C)** Coimmunostaining as in B at E80, near the end of the canalicular stage and the onset of alveolar epithelial differentiation, showing expansion of the SOX9⁻SOX2⁻ transition zone. The boxed area is enlarged on the right. Asterisk, flattened alveolar-like cells expressing AQP5. Arrows, AQP5⁺SOX2⁺ columnar epithelial cells in the terminal bronchiole region. Arrowhead, flattening cells in the transition zone. Scale bar, 100 µm.

The RB is a unique interface between alveoli and airways, defined by a columnar airway structure flanked by thin alveolar structures (ten Have-Opbroek et al., 1991; Umeda et al., 2025). To determine when swine RBs form, we first investigated when swine alveologenesis initiates. We also examined the distribution of SOX2+ airway epithelium and SOX9+ distal bud tips in relation to early alveolar epithelial differentiation. We then performed coimmunostaining for SOX2, a marker of airway epithelial progenitors, SOX9, a marker of distal multipotent bud tip progenitors, and AQP5, a marker of AT1 cells (Alanis et al., 2014; Desai et al., 2014). SOX9 and SOX2 colocalized at E40, the pseudoglandular stage of swine lung development (Fig. S1A; see also the porcine developmental atlas (Shimamura et al., 2022)). Coexpression of these markers has also been described in human embryonic lung tips (Nikolić et al., 2017). In contrast, SOX9 and SOX2 were segregated at E70, the canalicular stage (Fig. S1B). At this stage, AQP5+ cells were found in the transition zone between SOX9+ distal lung tip regions and SOX2+ proximal airway progenitors (Ke et al., 2025) (Fig. 1B). Bipotent alveolar progenitors have been reported in mice (Desai et al., 2014), but AQP5 staining alone does not establish bipotency. In this transition zone, AQP5+ cells were partially positive for SOX2 (Fig. 1B, asterisk). At the same stage, a subset of SOX2+ airway progenitors began to express AQP5 (Fig. 1B, arrows). At E80, the end of canalicular stage and the beginning of sacculation, we observed expansion of a SOX9−SOX2− double-negative transition zone, accompanied by a change in cell shape from SOX9+ columnar epithelium to flattened alveolar-like cells expressing AQP5 (Fig. 1C, asterisk). Intriguingly, we observed AQP5+SOX2+ columnar epithelium in the airway region (Fig. 1C, arrows) and flattening cells in the transition zone (Fig. 1C, arrowhead), but we did not observe SOX9+AQP5+ double-positive cells. Given that RBs form between SOX2+ terminal bronchioles and AQP5+ alveolar sacs, these results identify AQP5+SOX2+ cells as candidates for future lineage studies.

### Alveologenesis initiates in proximal lung regions around E80 and advances distally

To define where and when swine alveologenesis occurs, we next sampled three regions along the airway tree at E80, E90 and E104: proximal tissue near the main bronchus, middle tissue from small bronchiole regions, and distal tissue from the lung periphery (Fig. 2A). Morphometric comparison of SOX9+ lung bud number among the proximal, middle and distal regions revealed that the proximal regions of the lung had far fewer SOX9+ lung buds than the distal regions (Fig. 2B,C). Consistent with this observation, we observed more AQP5+ signal in proximal regions than in distal regions at E80 and E90 (Fig. 2C), indicating more advanced AT1 differentiation proximally. In mice, branching and conducting-airway differentiation advance distally, and SOX9 prevents premature expression of alveolar differentiation markers (Alanis et al., 2014; Chang et al., 2013). Our results show a proximal-to-distal gradient of alveolar maturation in swine; whether the equivalent regional gradient occurs in mice remains to be tested. By E104, the AQP5+ alveolar territory had expanded in all regions, but regional differences in tissue architecture persisted (Fig. 2C). Together, these results indicate that swine alveologenesis begins around E80 in proximal lung regions and progresses along a proximal-to-distal axis. To test this conclusion by an independent method, we quantified alveolar airspace area on H&E sections (Fig. 2D). At E104, the mean airspace area per region of interest was significantly larger in proximal than in distal regions (adjusted P = 0.0002; Fig. 2E). Because airspaces expand as condensed canalicular parenchyma undergoes sacculation and alveolar differentiation (Baskerville, 1976; Caminita et al., 2015), the larger proximal airspaces support the conclusion that proximal regions are developmentally ahead of distal regions at these stages.

**Fig. 2.**
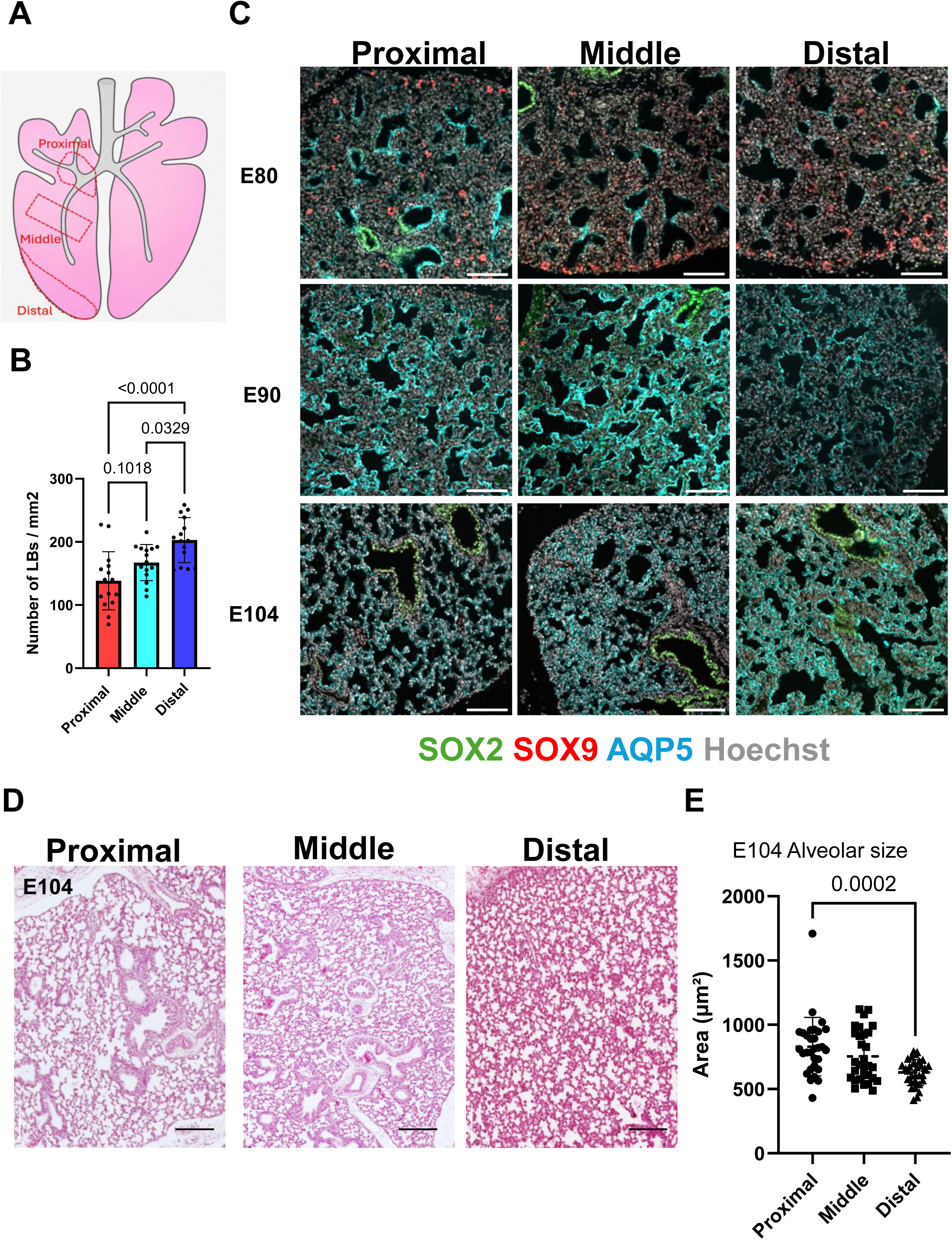
Swine alveologenesis initiates in proximal lung regions and advances distally. **(A)** Schematic of the proximal, middle, and distal regions sampled. **(B)** Number of SOX9⁺ lung buds (LBs) per mm² in the three regions at E80. Each dot represents one lobule (n = 15 lobules per region; five lobules per section from three fetuses). **(C)** Coimmunostaining for SOX2 (green), SOX9 (red) and AQP5 (cyan) with Hoechst nuclear staining (gray) in the proximal, middle, and distal regions at E80, E90, and E104. Scale bars, 100 µm. **(D)** Hematoxylin and eosin staining of the three regions at E104. Scale bars, 100 µm. **(E)** Airspace area in the three regions at E104. Each dot represents one region of interest (500 × 500 µm; ten per fetus; three fetuses per region). Data are mean ± SD in B and E. Ordinary one-way ANOVA followed by Tukey’s multiple comparisons test. P values are shown on the graphs.

### Respiratory bronchioles emerge preferentially in distal lung regions at E104

We next asked where RBs form within this proximal-to-distal program. We defined RBs as SOX2+ columnar epithelial tubes flanked on both sides by thin AQP5+ AT1 cells, located distal to terminal bronchioles and distinguished from terminal bronchioles by the SOX2 and AQP5 panel (Fig. 3A). The anatomical criteria are consistent with comparative descriptions (Umeda et al., 2025).

**Fig. 3.**
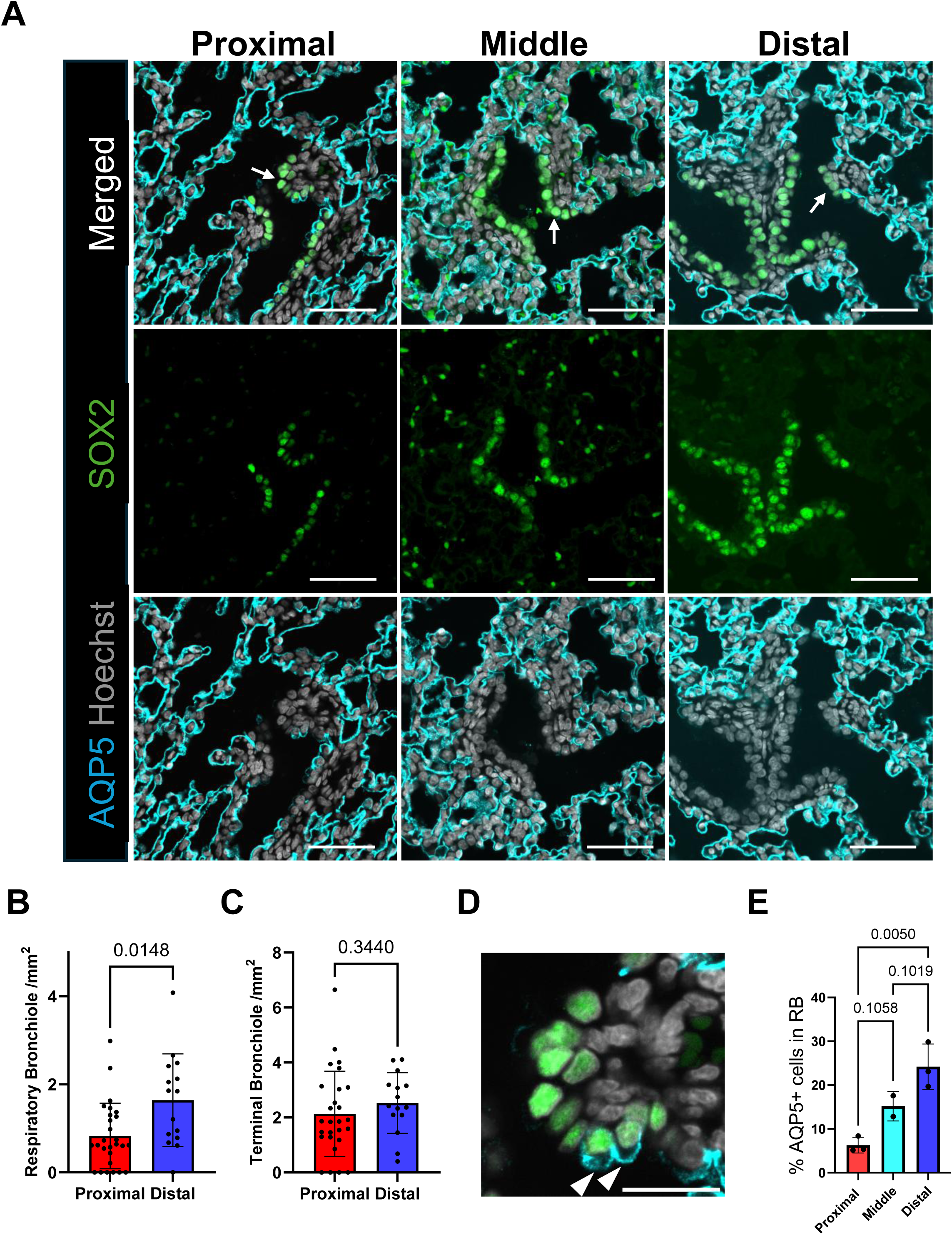
Respiratory bronchioles emerge preferentially in distal lung regions at E104. **(A)** Coimmunostaining for SOX2 (green) and AQP5 (cyan) with Hoechst nuclear staining (gray) in the proximal, middle, and distal regions at E104. Merged, SOX2 and AQP5/Hoechst images of the same fields are shown. Arrows, SOX2⁺ epithelium of respiratory bronchioles (RBs) flanked by AQP5⁺ epithelium. Scale bars, 50 µm. **(B,C)** Number of RBs (B) and terminal bronchioles (C) per mm² in the proximal and distal regions. Each dot represents one lobule (proximal, n = 27; distal, n = 15; from three fetuses per region). Lobules smaller than 0.5 mm² were excluded. Two-tailed unpaired t-test with Welch’s correction. **(D)** High-magnification image of an RB stained as in A. Arrowheads, SOX2⁺ cells with apical AQP5 staining. Scale bar, 100 µm. **(E)** Percentage of SOX2⁺ cells with apical AQP5 staining in RBs in the three regions. Each dot represents one fetus (proximal, n = 3; middle, n = 2; distal, n = 3). Ordinary one-way ANOVA followed by Tukey’s multiple comparisons test. Data are mean ± SD. P values are shown on the graphs.

At E104, structures meeting this definition were readily detected in distal regions but were significantly less frequent in proximal regions. Quantification of RB density confirmed fewer RBs per mm² in proximal than in distal regions (three fetuses; reported P = 0.0098; Fig. 3B). Thus, RB formation showed a regional bias opposite to that of alveologenesis. Although proximal regions initiated alveolar differentiation first, RBs emerged preferentially in the later-maturing distal regions. We also counted terminal bronchioles, which lie immediately proximal to RBs. Unlike RBs, terminal bronchioles did not differ in abundance between distal and proximal regions (Fig. 3C). Interestingly, within RBs, a subset of SOX2+ columnar epithelial cells was apically covered by AQP5 staining (Fig. 3D, arrowheads). These SOX2+AQP5+ double-positive cells were enriched in distal rather than proximal regions (Fig. 3E), suggesting a unique population of AQP5+SOX2+ RB cells. To characterize the cellular composition of RBs, we next quantified the proportions of SCGB3A2+ secretory cells and P63+ basal cells within the RB epithelium. Neither the fraction of SCGB3A2+ cells nor the fraction of P63+ cells among SOX2+ RB cells differed significantly across regions (Fig. 4A,B).

**Fig. 4.**
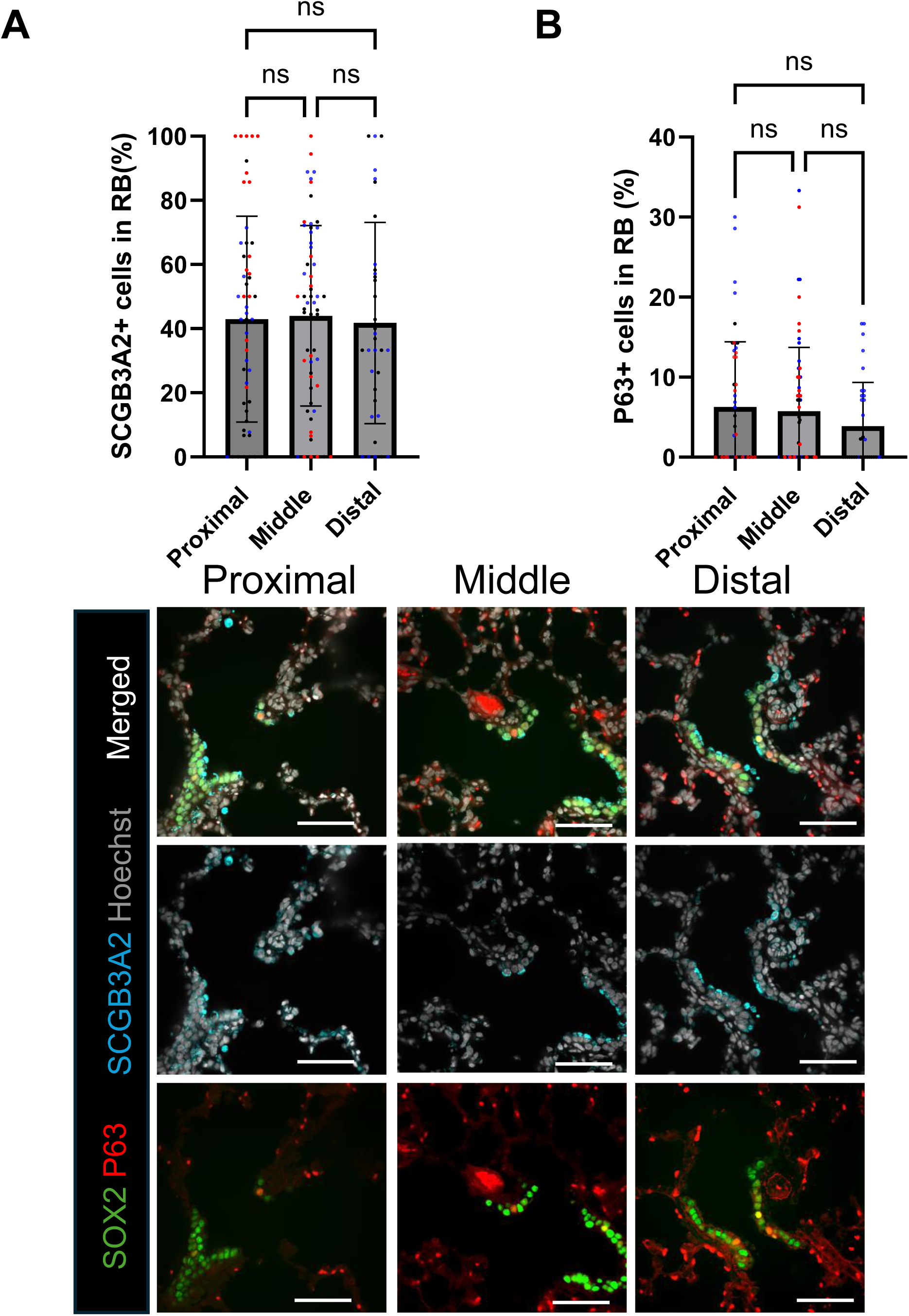
**SCGB3A2**⁺ **and P63**⁺ **cells in respiratory bronchioles do not differ significantly across regions. (A,B)** Percentage of SCGB3A2⁺ (A) and P63⁺ (B) cells among SOX2⁺ cells in RBs in the proximal, middle, and distal regions at E104. Each dot represents one RB, and dot colors indicate individual fetuses (proximal and middle, n = 3; distal, n = 2). Data are mean ± SD. Ordinary one-way ANOVA followed by Tukey’s multiple comparisons test. (C) Representative coimmunostaining for SOX2 (green), P63 (red), and SCGB3A2 (cyan) with Hoechst nuclear staining (gray) in the three regions. Merged, SCGB3A2/Hoechst and SOX2/P63 images are shown. Scale bars, 20 µm.

For comparison, we examined the same markers in the developing mouse lung. In the mouse lung at E15.5, SOX2+ airway epithelium terminated at the distal airway boundary without intervening SOX2+ columnar segments flanked by AQP5+ AT1 cells and without AQP5+SOX2+ RB-like cells (Fig. S2), consistent with the absence of RBs in this species (Basil et al., 2022; Mulka et al., 2026; Umeda et al., 2025). This comparison supports the idea that the swine lung, unlike the mouse lung, builds an RB compartment during development.

## Discussion

How specialized structures are positioned within a growing organ is a fundamental problem in developmental biology. Here, we identify an unexpected spatial relationship between regional lung maturation and RB formation in the developing swine lung. The regional loss of SOX9+ epithelial buds and the acquisition of AQP5+ alveolar epithelial features occurred earlier in proximal than in distal lung regions. In contrast, structures meeting our operational definition of RBs, namely SOX2+ columnar epithelium interrupted or flanked by AQP5+ attenuated alveolar epithelium, were more abundant in distal regions at E104. Thus, RB formation did not simply follow the regional progression of alveolar epithelial maturation. Instead, it formed a countergradient, suggesting that anatomical position modifies the developmental competence to establish this specialized airway and alveolar interface.

RB ontogeny has previously been examined morphologically in fetal rhesus monkeys (Tyler et al., 1988; Tyler et al., 1989). These studies described the appearance of alveolar outpocketings within distal airways and the differentiation of spatially distinct ciliated and nonciliated epithelial populations (Tyler et al., 1988; Tyler et al., 1989). Notably, alveolarization was reported to occur concurrently near the most distal airway cartilage and in the distal lung parenchyma, with RB alveolarization subsequently extending distally along the airway over a short developmental interval (Tyler et al., 1988; Tyler et al., 1989). Our findings extend these observations by relating RB emergence to regional differences in alveolar epithelial maturation across the developing lung. Importantly, the proximal-to-distal axis along an individual airway or acinus is not necessarily equivalent to the proximal, intermediate and distal anatomical regions sampled across a lung lobe. Future three-dimensional mapping will therefore be required to integrate these branch-level and organ-level spatial axes.

Descriptions of the distal porcine airway have not been uniform. Earlier anatomical reviews described porcine RBs as short and less well defined than their human counterparts and reported that neonatal porcine RBs connect to paired alveolar ducts (Rogers et al., 2008). More recently, comparative histology identified RBs in domestic pigs and microminipigs, defined by the coexistence of bronchiolar and alveolar epithelia distal to terminal bronchioles (Umeda et al., 2025). In contrast, another recent comparative classification described pigs as having few or no RBs (Mulka et al., 2026). These discrepancies may reflect the absence of epithelial markers such as the SOX2 and AQP5 used here, as well as differences in anatomical definitions, developmental stage, breed or tissue orientation, or the short length of porcine RBs. By applying an explicit epithelial definition, our findings support the presence of RBs in the fetal Yucatan minipig and provide developmental evidence for their emergence. However, analysis of one porcine line cannot by itself establish that the same developmental pattern occurs in all porcine breeds, which emphasizes the need for cross-breed and postnatal validation.

Interpretation of these findings also requires careful consideration of developmental stage. Published staging schemes place the porcine lung in the canalicular phase at E80 and E90, the saccular phase beginning at approximately E99, and the alveolar phase beginning at approximately E104 (Baskerville, 1976; Caminita et al., 2015). Consistent with this sequence, differentiation of type 1 and type 2 alveolar epithelial cells and formation of the air-blood barrier have been reported by approximately E92, whereas overt alveolar formation and epithelial maturation become prominent around E105 (Baskerville, 1976; Caminita et al., 2015). Thus, our time course spans regional alveolar epithelial differentiation, sacculation and the onset of alveologenesis rather than a single homogeneous phase of alveolar development. Within this framework, the SOX9 and AQP5 patterns indicate earlier alveolar epithelial maturation proximally, with distal tip progenitor persistence providing a developmental precedent in mice (Alanis et al., 2014; Chang et al., 2013), whereas RB enrichment follows the opposing regional pattern.

Our regional analysis showed that swine alveologenesis initiates proximally and advances distally. The lung develops through branching morphogenesis that extends from the proximal foregut tube toward the periphery, and SOX9+ multipotent bud progenitors persist longest at the distal tips (Alanis et al., 2014; Chang et al., 2013; Metzger et al., 2008). A developmental delay in the distal region is therefore a reasonable expectation, and our SOX9 immunostaining supports this interpretation. This regional timing of alveolar maturation should be distinguished from the proximal-to-distal wave of conducting-airway differentiation that terminates at the bronchoalveolar boundary in the mouse (Alanis et al., 2014). The former concerns when each region matures, whereas the latter concerns how epithelial identity is allocated along the airway. Based on the proximal-first timing of alveologenesis, we initially hypothesized that RBs would also appear first, and more abundantly, in proximal regions. However, we observed the opposite. This paradox suggests at least two possible mechanisms, which are not mutually exclusive. One possibility is that a suppressive mechanism restricts the RB program in proximal regions, where an earlier transition toward alveolar differentiation may close the window for RB formation and render proximal regions more similar to rodent lungs. Another possibility is that the distal niche actively licenses the RB program. Further analyses using approaches that modify the niche will be required to distinguish between these possibilities.

At the cellular level, we identified a population of SOX2 and AQP5 double-positive cells that was more frequent in distal than in proximal regions. Although lineage relationships remain to be determined, these cells may represent a transitional population from SOX2+ columnar epithelium to AQP5+ AT1 cells that forms the RB niche. Interestingly, AQP5+SOX2+ cells also emerged in the transition zone between SOX2+ and SOX9+ cells at E70 and E80, but they were not seen in the E15.5 mouse lung. Their contribution to the RB niche remains to be determined. Given that the signaling pathway regulating the formation of the RB niche is unknown, these double-positive cells can serve as a landmark for determining the mechanism of niche formation (Fig. 3D,E). The developmental relationship of these double-positive cells to the recently described RAS cells of the adult human RB (Basil et al., 2022) will be an important question for future work. In addition, our analysis of SCGB3A2 and P63 showed no statistically significant regional differences in the fractions of cells positive for either marker (Fig. 4A,B).

The species distribution of RBs raises an evolutionary question. RBs are present in humans, nonhuman primates and pigs and, among rodents, in the capybara, the largest living rodent, but they are absent in mice and rats (Mulka et al., 2026; Tyler et al., 1988; Umeda et al., 2025). This distribution raises the possibility of an association with lung size, but the selected species and illustrative size groups do not test that hypothesis (Fig. 5). The presence of RBs in the capybara is compatible with this possibility (Umeda et al., 2025). However, size alone may not fully explain this distribution: an ultrastructural study reported an abrupt junction between terminal bronchioles and alveolar ducts in horses (Pirie et al., 1990; Umeda et al., 2025). Inhaled particles can preferentially deposit and persist in the RB territory (Pinkerton et al., 1995). Separately, the terminal respiratory unit is associated with a subset of peripheral lung adenocarcinomas (Yatabe et al., 2005). The RB may therefore represent an evolutionary trade-off: a structure that supports large acini and distal clearance at the cost of creating a focal site of disease susceptibility. In this view, the absence of RBs in some small rodents and their presence in large-lunged mammals would reflect constraints of lung scale and acinar geometry rather than a protective adaptation per se. Interestingly, the naked mole rat, a small fossorial rodent that lives in dusty burrows, lacks RBs but retains large-diameter airways up to the terminal bronchioles, despite its remarkable longevity and cancer resistance (Geltinger et al., 2025; Umeda et al., 2025). Whether this feature contributes to longevity or cancer resistance remains unknown.

**Fig. 5.**
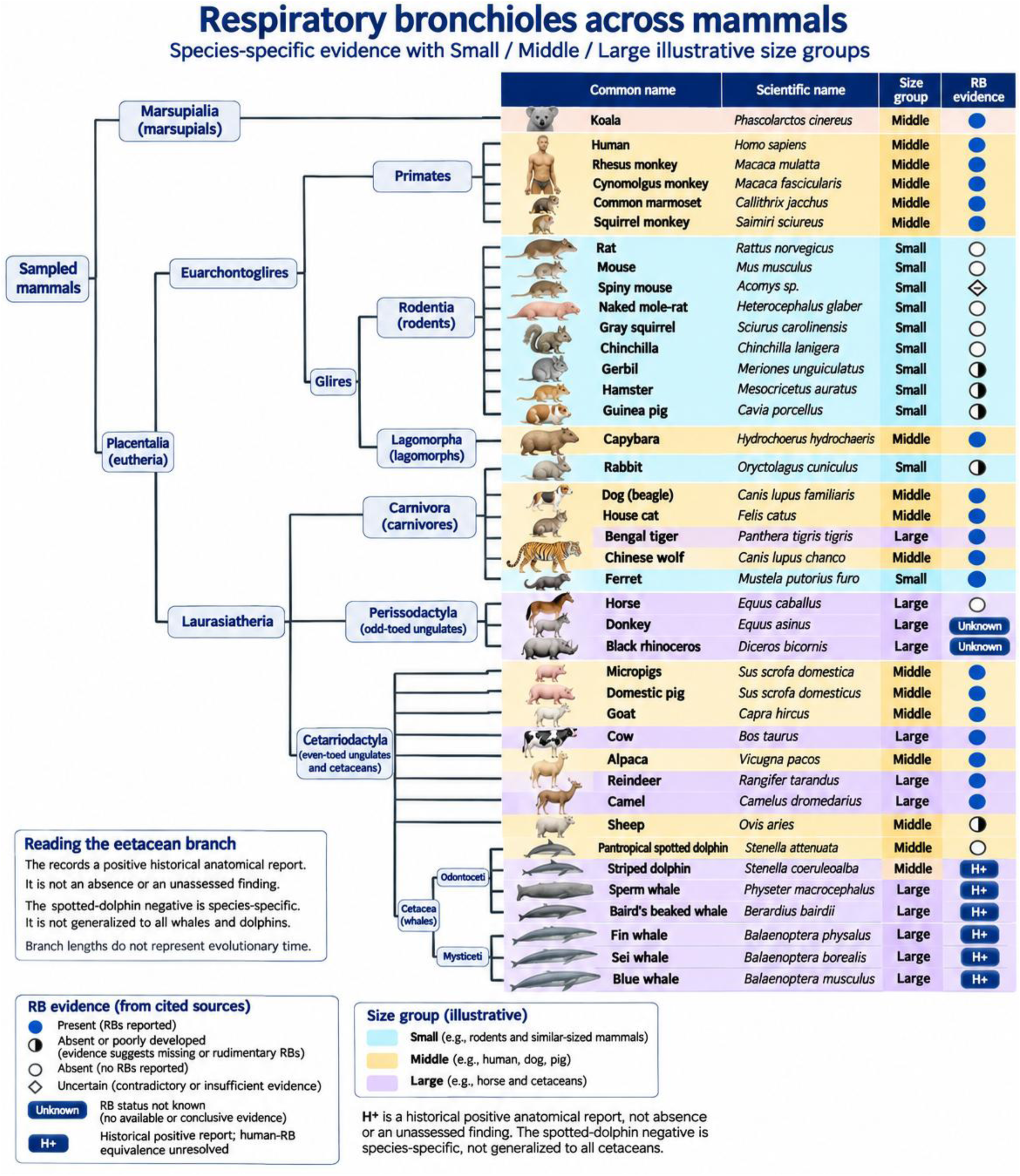
Distribution of respiratory bronchioles across mammals. Reported respiratory bronchiole (RB) status is shown for selected mammalian taxa. The broad placental topology follows the published phylogeny (Foley et al., 2023); selected lineages are collapsed, and branch lengths do not represent evolutionary time. Filled circles indicate RBs reported as present; half-filled circles, absent or poorly developed; open circles, absent; question marks, unresolved in the examined specimen; and NA, not assessed in the sources used here. Comparative anatomical classifications are from Tables 1 and 2 of the survey (Umeda et al., 2025). H+ marks historical descriptions of RBs or apparently equivalent structures in striped dolphin (pp. 36–37), sperm whale (pp. 38–39), Baird’s beaked whale (p. 38), fin whale (pp. 39–40), sei whale (p. 41) and blue whale (pp. 41–42) (Murata, 1951); equivalence to the human RB has not been established. The negative finding in the pantropical spotted dolphin is species-specific. Colors denote illustrative size groups, not measured body-mass thresholds. The figure does not test an association with body size or infer ancestral states.

**Table 1.** Primary antibodies used for immunofluorescence.

| **Antigen** | **Host** | **Clonality (clone)** | **Supplier** | **Cat. no.** | **Dilution** | **Section** |
|---|---|---|---|---|---|---|
| AQP5 | Rabbit | Monoclonal | Abcam | ab92320 | 1:1000 | Paraffin, Frozen |
| SOX2 | Rat (IgG2a, κ) | Monoclonal | eBioscience (Thermo Fisher Scientific) | 14-9811-82 | 1:300 | Paraffin, Frozen |
| SOX9 | Goat | Polyclonal | R&D Systems | AF3075 | 1:450 | Paraffin, frozen |
| P63 | Mouse | Monoclonal (4A4) | Abcam | ab735 | 1:400 (TSA) | Frozen |
| SCGB3A2 (UGRP1) | Goat | Polyclonal | R&D Systems | AF3545 | 1:200 | Frozen |

Finally, in the developing swine lung, the distal enrichment of RBs contrasts with the proximal-to-distal pattern of alveolar epithelial maturation. Defining this program matters in two directions. For developmental biology, it offers a tractable system for testing how position and the timing of differentiation shape a specialized epithelial niche. For regenerative medicine, it provides a comparative framework for investigating how to model the human RB niche.

## Materials and Methods

### Animals

Timed-pregnant Yucatan miniature pigs (Sus scrofa domesticus) were obtained from Sinclair BioResources (MO, USA). Fetuses were collected at embryonic day (E) 72, E80, E90, E99, and E104 (full term, approximately E114). Embryonic day was determined by insemination/breeding date, defined as E0. Unless otherwise stated, three fetuses were analyzed per time point.

CD-1 mice, originally purchased from Charles River Laboratories and maintained in-house for several generations, were used for timed matings (the morning of the vaginal plug was defined as E0.5), and embryos were collected at E15.5.

All procedures were approved by the Columbia University and Mayo Clinic Institutional Animal Care and Use Committees and the U.S. Army Medical Research and Materiel Command (USAMRMC) Animal Care and Use Review Office.

### Tissue preparation

Fetal lungs were dissected and fixed in 4% paraformaldehyde (PFA) in PBS overnight at 4 °C. For paraffin sections, fixed tissues were dehydrated through a graded ethanol series, cleared in xylene, embedded in paraffin, and sectioned at 5 µm. For frozen sections, fixed tissues were cryoprotected sequentially in 20% and 30% sucrose in PBS at 4 °C, embedded in optimal cutting temperature (OCT) compound, and sectioned at 8 µm using a cryostat.

### Histological analysis

Paraffin sections (5 µm) were stained with hematoxylin and eosin (H&E) using standard protocols.

### Immunofluorescence staining

Paraffin and frozen sections were used for SOX2, SOX9, and AQP5 staining. Paraffin sections were used for E80, E90, E99, and E104 samples, whereas frozen sections were used for E70 and E80 (Fig. 1B,C). Paraffin sections were deparaffinized and rehydrated, and heat-induced antigen retrieval was performed in Tris-based buffer (Tris-EDTA, pH 8.5) using an autoclave or pressure cooker. Sections were blocked with 5% normal horse serum and incubated with primary antibodies (Table 1) overnight at 4 °C.

Frozen sections were also used for SCGB3A2, P63, and SOX2 staining. For the frozen section, heat-induced antigen retrieval was performed in citrate buffer, followed by primary antibody incubation as described above. P63 signal was amplified by tyramide signal amplification. Endogenous peroxidase activity was quenched with 0.3% H2O2 before blocking. After incubation with the anti-P63 antibody, sections were incubated with an HRP polymer-conjugated horse anti-mouse IgG antibody (ImmPRESS, rat-adsorbed; Vector Laboratories, MP-7422), followed by Cy3-conjugated tyramide (AAT Bioquest, 11065).

For all other antigens, primary antibodies were detected with donkey secondary antibodies conjugated to CF488A, CF568, or CF647 (Biotium; 1:300) for 2–3 h at room temperature. Nuclei were counterstained with Hoechst, and slides were mounted with ProLong Gold Antifade Mountant (Thermo Fisher Scientific).

### Imaging and regional analysis

Images were acquired using a Keyence BZ-X810 fluorescence microscope and a Zeiss Axio Observer 7 microscope equipped with a Cicero spinning-disk confocal microscopy system. For lungs at E80 and later, the proximal, middle, and distal regions were analyzed separately (Fig. 2A). The distal region was defined as the peripheral, subpleural parenchyma at the outer edge of the lobe, and the proximal region as the parenchyma closest to the main bronchus at the hilum. The region between the proximal and distal regions was defined as the middle region. For SCGB3A2 and P63 staining at E104, the distal region was analyzed in two fetuses.

### Airspace morphometry

Airspace size was quantified on H&E-stained sections using a published method with adaptations (Li et al., 2024), including image conversion and threshold setting. Whole sections were imaged by tile scanning, and ten regions of interest (ROIs) of 500 × 500 µm were selected from each of the proximal, middle, and distal regions per fetus (E104: n = 3 fetuses per region; E99: n = 2 for the distal region and n = 3 for the middle and proximal regions). Because the pixel size differed among image files despite identical acquisition settings, spatial calibration (µm/pixel) was set individually for each image based on the image metadata or the embedded scale bar before analysis. Airspaces were measured using the Analyze Particles function of ImageJ (version 1.54p; Java 1.8.0_322) with the size range set to 20–infinity µm²; particles smaller than 20 µm² were excluded as noise. The mean airspace area (µm²) was calculated across the ten ROIs per region for each fetus.

### Quantification of lung buds at E80

E80 lung sections immunostained for SOX2, SOX9, and AQP5 were analyzed from three fetuses. Five lobules per section were analyzed. Lung buds (LBs) were identified based on epithelial bud morphology. In addition, a cluster of three or more SOX9+ nuclei was counted as an LB if it did not exhibit a saccular morphology. LBs located within 150 µm of the pleural surface were counted, and LB density was calculated as the number of LBs per mm² of the area within 150 µm of the pleural surface. Counting was performed manually by a single investigator who was not blinded to the sample identity.

### Quantification of terminal and respiratory bronchioles

Respiratory and terminal bronchioles in E104 porcine fetal lungs were manually annotated on stitched immunofluorescence images (0.65 µm/pixel) using the Cell Counter plugin in Fiji. Respiratory bronchioles were defined as flat or convex segments of SOX2⁺ epithelium flanked by AQP5⁺ epithelium. Terminal bronchioles were defined as SOX2⁺ epithelium with a concave profile (visually estimated angle of less than approximately 160°). Each SOX2⁺ epithelial segment meeting the criteria for a respiratory bronchiole was counted individually. Pulmonary lobules were outlined as polygon regions of interest, and each airway was assigned to the lobule containing its x–y coordinate using custom Python scripts; airways outside the lobules were not counted. Lobules smaller than 0.5 mm² were excluded (15 of 57 lobules). Airway density was calculated for each lobule as the number of airways divided by the lobule area (airways/mm²).

## Statistical analysis

Data are presented as mean ± standard deviation (SD). Comparisons between two groups were performed using an unpaired two-tailed t-test with Welch’s correction, and comparisons among three groups were performed using ordinary one-way analysis of variance (ANOVA) followed by Tukey’s multiple comparisons test. Statistical analyses were performed using GraphPad Prism (version 10.5.0; GraphPad Software). P < 0.05 was considered statistically significant. Each n represents an individual fetus (biological replicate).

## Use of AI tools

Claude (Anthropic) and ChatGPT (OpenAI) were used for English-language editing and formatting. The schematics in Fig. 1A and Fig. 5 were prepared with the assistance of ChatGPT (OpenAI). The authors are responsible for reviewing and verifying the final content.

## Acknowledgements

We thank Zurab Ninish for his technical assistance with harvesting swine fetuses. We sincerely appreciate the considerate support and scientific input from Dr. Wellington Cardoso at the Columbia Center for Human Development (CCHD) and the members of Cardoso’s lab and CCHD. We acknowledge the support from the CCHD Medicine Microscopy core (MMC).

## Competing interests

No competing interests declared.

## Author contributions

Y.S. and S.A. designed and performed most of the experiments and analyzed the data. K.T. performed morphometric analysis. A.M., D.S., and K.Y. harvested swine fetuses. H.S., J.T., A.S., S.K., and Y.H. supported swine fetus dissection and sample preparation. T.N. and R.W. supported and performed the paraffin-block preparation. S.D., K.F., and S.M. gave critical scientific advice, M.M. designed the research plan, conceptualized the idea, and interpreted the results. Y.S. and M.M. wrote the paper.

## Funding

This work was funded by NIH/NHLBI (1R01 HL148223-01) and the U.S. Department of Defense (PR190557 and PR191133) to M.M., and JSPS Overseas Research Fellowship (JSPS 20240622) and The Kaikokai Medical Foundation to Y.S.

## Supplementary information

**Fig. S1. SOX2 and SOX9 expression patterns in the swine lung at E40 and E70. (A)** Coimmunostaining for SOX2 (green) and SOX9 (red) with Hoechst nuclear staining (gray) at E40, the pseudoglandular stage. The boxed area is enlarged, with merged and single-channel images. Asterisk, distal tip epithelium coexpressing SOX2 and SOX9, as previously reported (Shimamura et al., 2022). Scale bar, 500 µm. **(B)** Coimmunostaining as in A at E70, the canalicular stage, showing segregation of SOX2⁺ airway epithelium from SOX9⁺ distal tips. Scale bar, 500 µm.

**Fig. S2. Absence of respiratory bronchiole-like structures in the mouse lung at E15.5.** Coimmunostaining for SOX2 (green), SOX9 (red) and AQP5 (cyan) with Hoechst nuclear staining (gray) in the mouse lung at E15.5. Merged and single-channel images are shown. Scale bars, 100 µm.

## Notes

### Competing Interest Statement

The authors have declared no competing interest.

