## Supplementary figures and images for "Retrograde emergence of respiratory bronchioles during proximodistal lung alveologenesis"

### Supplimental Figure

**A** Pig E40

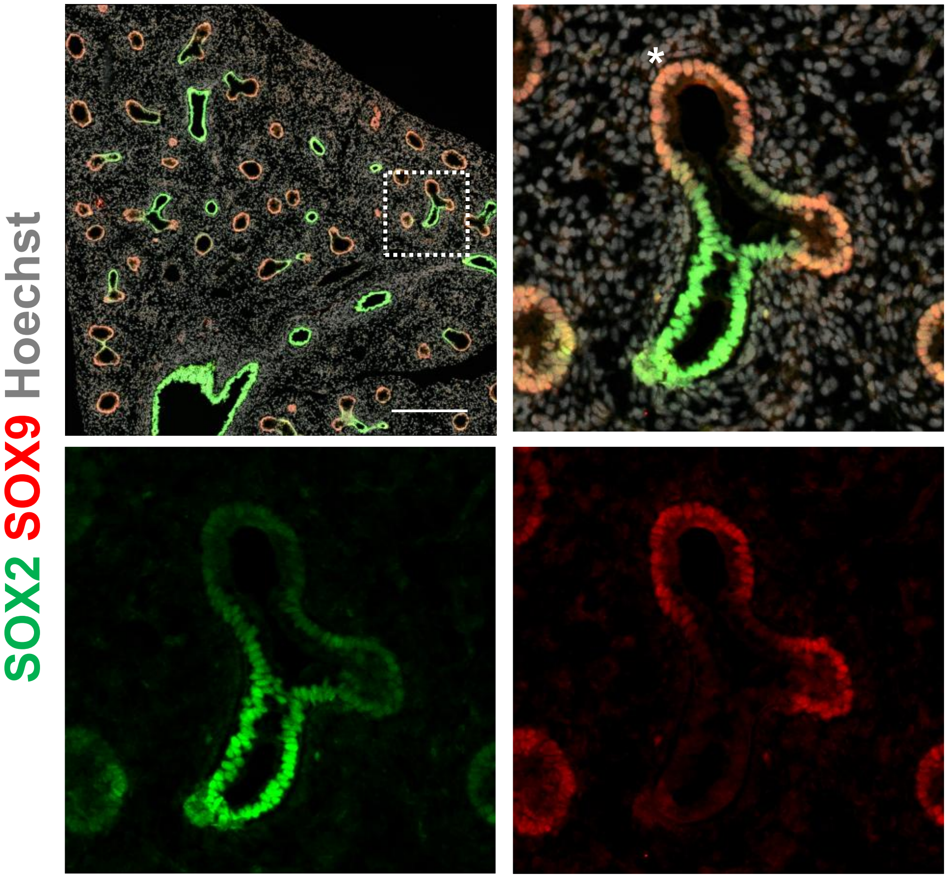


**B** Pig E72

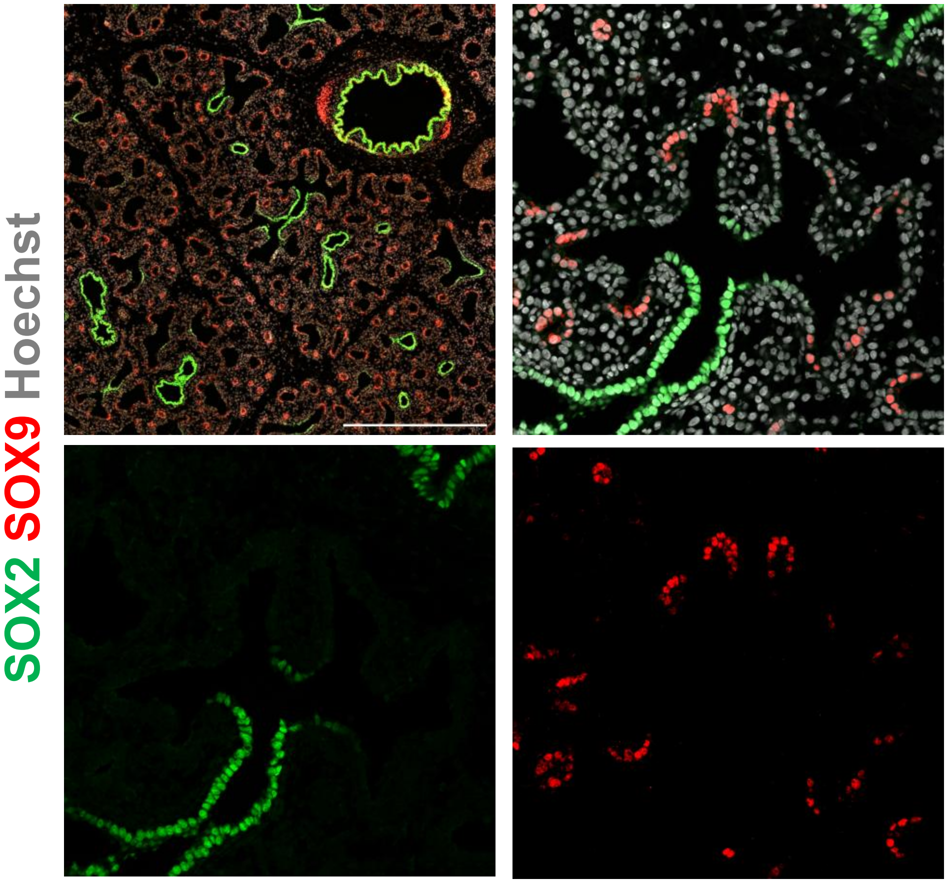


Sup. Fig. 1

Mouse E15.5

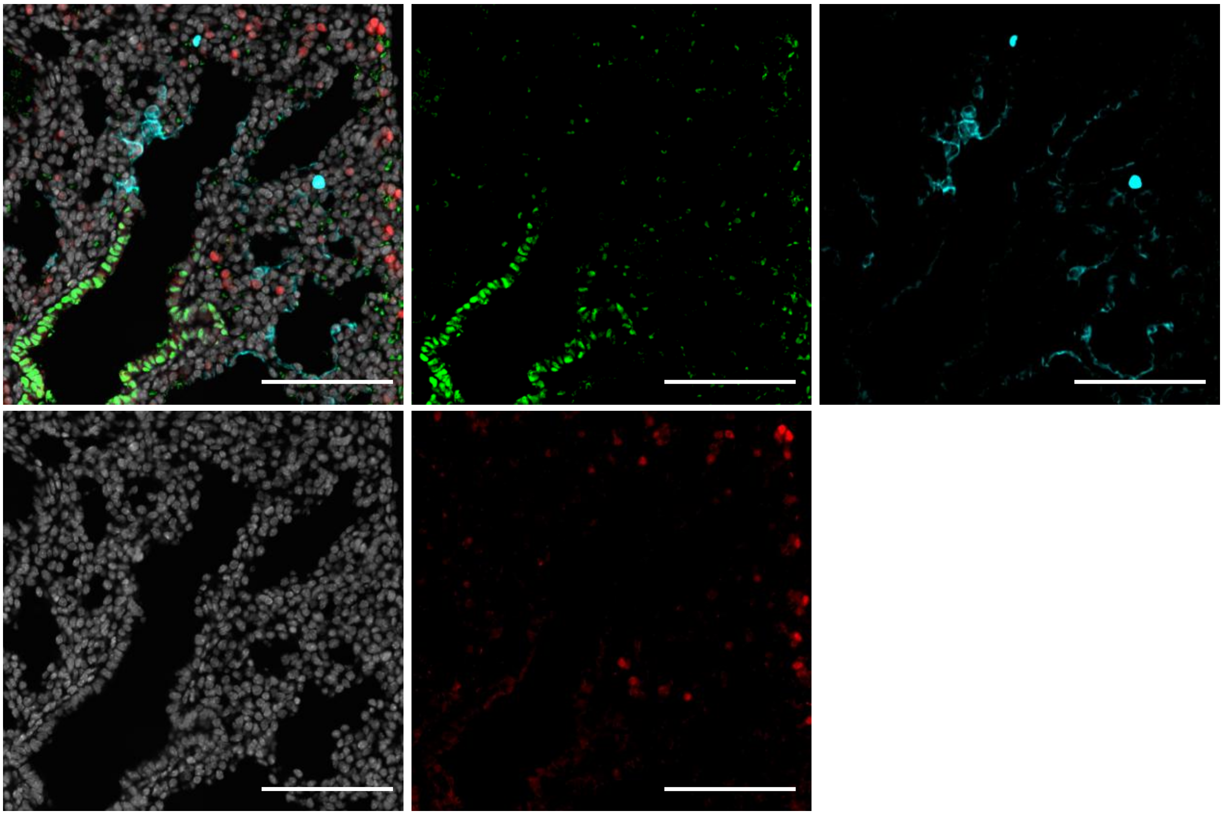

SOX2 SOX9 AQP5 Hoechst

Sup. Fig. 2
